# Allulose, Erythritol, and Sorbitol May Activate An Oral Metabolic Signaling Pathway

**DOI:** 10.64898/2026.11.30.770330

**Authors:** Paul A.S. Breslin, Akiko Izumi, Anilet Tharp, Tadahiro Ohkuri, Yoshiaki Yokoo, Nancy E. Rawson, Robert F. Margolskee, Linda J. Flammer

## Abstract

Human oral glucose detection involves two pathways: 1) a T1R2/T1R3 taste receptor and 2) an oral metabolic signaling pathway (MSP) including a sodium-glucose linked co-transporter (SGLT), glucokinase, and an ATP sensitive K channel (K_ATP_). Some monosaccharides and polyols, including allulose (0.4 kcal/gram), erythritol (0.04 kcal/gram), and sorbitol (2.6 kcal/gram), carry fewer calories than glucose (4 kcal/gram). We determined here if they engage the SGLT component of an oral MSP, which has implications for their use in low calorie foods. We compared their oral detection thresholds with and without the addition of sodium (NaCl, 20 mM), which is co-transported with glucose by SGLT and should decrease detection thresholds (enhance sensitivity). The addition of NaCl did not lower their detection thresholds. We then compared their oral detection thresholds with and without the SGLT inhibitor phlorizin. Phlorizin significantly raised detection thresholds (impaired detection) for all three sweeteners. Phlorizin may, however, also inhibit GLUT sugar transporters in addition to SGLTs ^1^, and may block the K_ATP_ channel, another MSP component ^2-5^. Clearly the oral detection of these polyols is reliably impaired by the addition of phlorizin. These data provide support for rare sugar and sugar alcohols transport into taste cells by the SGLT or possibly GLUTs and, therefore, their participation in an oral MSP. Thus, these compounds may be useful for public health purposes in foods by engaging metabolic signaling while carrying relatively few calories.

## INTRODUCTION

Sweet taste stimuli are all known to act on the oral sweetener receptor TAS1R2-TAS1R3 ^6-8^. Saccharide sweeteners may also engage an additional taste signaling pathway. To this point, mouse taste bud cells were found to contain the same molecular components as do pancreatic beta islet of Langerhans cells, which use a multi-step metabolic signaling pathway (MSP) to detect glucose in the blood ^3^. Pancreatic Beta islet cells indicate increases in blood glucose via: A) the transport of glucose into the cells via molecular carriers such as GLUTs, B) glucokinase action on glucose and the oxidative phosphorylation of glucose in mitochondria to produce several ATP molecules, and lastly, C) the closing of potassium channels that are gated by ATP (K_ATP_ channel) (Kir6.1 and SUR) ^9^. The presence of glucose transporters ^2^, glucokinase, and the ATP gated potassium channels K_ATP_ have all been identified in mouse taste bud cells ^3^. Thus, it appears that mouse taste bud cells are capable of identifying when a “sweetener” is transportable and metabolizable to ATP ^3, 10^. This system appears functional in mice, as oral stimulation with sugars in the absence of the Tas1r2-Tas1r3 sweetener receptors continues to elicit anticipatory insulin responses to sugar ^11^.

More recently, Breslin et al. ^12^ showed that a similar oral glucose MSP exists and is functional in humans. In a series of psychopharmacological experiments, oral detection thresholds for the caloric sweetener glucose were enhanced with the addition of sodium (NaCl), but not for the non-caloric sweetener sucralose, indicating glucose but not sucralose is transported into the cell via the sodium-glucose co-transporter (SGLT). Further, the use of the SGLT inhibitor phlorizin inhibited the detection threshold for glucose but had no effect on detection threshold for sucralose. Additionally, there were no changes in the detection threshold for the caloric sugar fructose with the addition of either NaCl or phlorizin because fructose is not transported by SGLT, but rather by GLUT5 ^13-15^. Finally, the detection threshold for the glucose analog α-methyl-D-glucopyranoside (MDG), which is co-transported with sodium by SGLT but is not metabolized to produce adenosine triphosphate (ATP) ^16^, was enhanced by the addition of NaCl and inhibited by phlorizin. The existence of such a human oral metabolic signaling pathway for glucose might help explain the preference for sugared beverages over non-caloric sweetener beverages in the marketplace.

More recently there has been increasing interest in low calorie sugars and sugar alcohols in foods and beverages. The rare sugar, allulose (0.4 kcal/gram), as well as the sugar alcohols, erythritol (0.04 kcal/gram) and sorbitol (2.6 kcal/gram), are caloric, albeit less than glucose (4 kcal/gram). These natural sweeteners from fruits and vegetables are useful in developing foods and beverages due to their reduced-calorie profiles. That they are sweet at moderate concentrations necessitates that they activate the TAS1R2-TAS1R3 receptor ^17-19^. But it is unclear at this time, whether they also activate a metabolic signaling pathway. As polyol sweeteners, it is possible they activate a human oral MSP, as glucose does ^12^. This could occur early in the signaling pathway, the first step of which is saccharide transport with sodium by SGLT and electrogenically activating the cell via sodium ion movement across the membrane, as the non-caloric glucose analog MDG does. Alternatively, this could also occur late in the signaling pathway, if they generate sufficient ATP upon transport into the cell, which would then close ATP-gated K channels and activate the cell.

SGLT1 is selective, however, in which polyols its transports. For example, it transports glucose and galactose with sodium (two sodium ions with one sugar molecule), but does not transport fructose. Moreover, SGLT does not require that saccharides it transports be metabolizable, since it also transports the non-caloric glucose analog MDG. If the detection thresholds of allulose, erythritol, and sorbitol are enhanced by NaCl and impaired by phlorizin, this would suggest they involve SGLT as part of an MSP in their detection, since phlorizin is principally an inhibitor of SGLT1 and SGLT2^20^. We hypothesized that SGLTs may recognize and transport these polyols with sodium and, therefore, they would activate an oral MSP. If so, they may be used to develop foods and beverages that are perceived in the mouth to have more calories than they actually deliver. This could have positive implications for public health by reducing intake of sucrose and high-fructose corn syrup and overall calories by utilizing low-calorie natural sugars that may be none-the-less rewarding.

## MATERIALS AND METHODS

### Ethics Statement

All research was conducted according to the principles expressed in the Declaration of Helsinki, and approved by an Institutional Review Board at the University of Pennsylvania (IRB #701334). Subjects provided written, informed consent on forms approved by the Institutional Review Board prior to participation.

### Experiment 1 – Effect of NaCl

#### Hypothesis

We hypothesized that when tested with added NaCl, allulose, erythritol, and sorbitol will have enhanced oral sensitivity (lower detection thresholds) compared to the same stimuli without added NaCl.

#### Subjects

For the allulose condition, twelve healthy adults (7 female, 5 male; mean age = 43 years, S.D. = 8) participated. For the erythritol condition, eleven healthy adults (7 female, 4 male; mean age = 40 years, S.D. = 9) participated. For the sorbitol condition twenty healthy adults (14 female, 6 male; mean age = 35 years, S.D. = 4) participated; note that only eleven participated in the phlorizin condition with sorbitol. Subjects were recruited from the surrounding community, and paid for their time.

#### Stimulus Materials For All Studies

Stimuli included filtered water (Milli-Q Water Purification System); serial dilutions of allulose (> 99.6% pure, Matsutani Chemical Industry Co., Ltd., Japan) in filtered water in 1/8 log steps ranging from 0.73 – 73 mM; serial dilutions of allulose and 20 mM NaCl (> 99.0% Fisher Scientific, USA) and 0.2 mM phlorizin (>98.0%, Cayman Chemical Company, USA) in filtered water in 1/8 log steps ranging from0.73 – 73 mM; serial dilutions of erythritol (> 99% purity, Sigma, China) in filtered water in 1/8 log steps ranging from 0.81 – 80.7 mM; serial dilutions of erythritol and 20 mM NaCl (Fisher Scientific, USA) and 0.2 mM phlorizin (>98.0%, Cayman Chemical Company, USA) in filtered water in 1/8 log steps ranging from 0.81 – 80.7 mM; serial dilutions of sorbitol (> 98% purity, Sigma, France) in filtered water in 1/8 log steps ranging from 0.81 – 80.7 mM; serial dilutions of sorbitol and 20 mM NaCl (Fisher Scientific, USA) and 0.2 mM phlorizin (>98.0%, Cayman Chemical Company, USA) in filtered water in 1/8 log steps ranging from 0.81 – 80.7 mM. Stimuli were presented at room temperature. Tests were conducted in duplicate. The structures of allulose, erythritol, and sorbitol are presented in Figure 1 and can be compared to fructose, most similar to allulose, and glucose, most similar to sorbitol.

**Figure 1.**
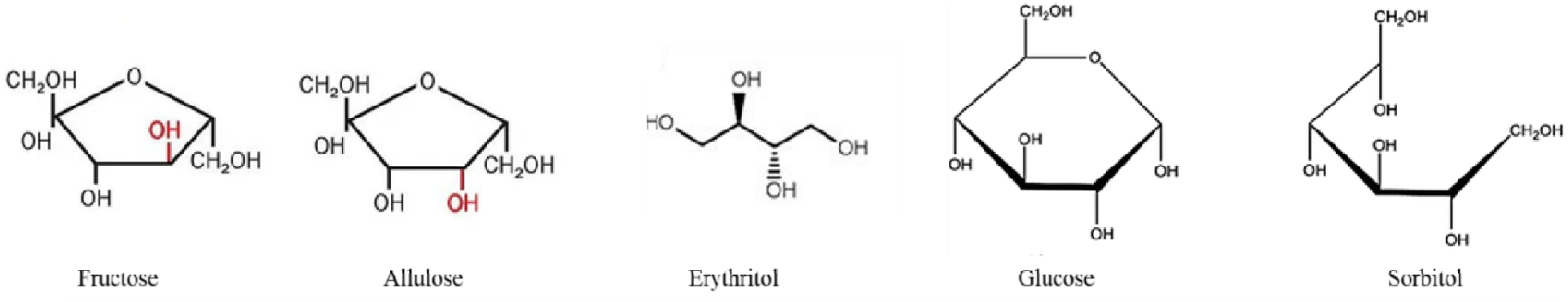
Structures of Allulose, Erythritol, and Sorbitol Compared to Fructose and Glucose. Depicted are the skeletal structures from left to right of fructose, allulose, erythritol, glucose, and sorbitol. All five structures are polyols. All have six carbons except erythritol which as four. Fructose and allulose are similar to each other, and glucose and sorbitol are similar to each other.

#### Detection Threshold Method

Subjects completed six sessions each with a replicate. The sessions measured absolute detection thresholds for (i) allulose, (ii) allulose with 20 mM NaCl (n=12), (iii) erythritol (iv) erythritol with 20 mM NaCl (n=1), (v) sorbitol, (vi) sorbitol with 20 mM NaCl (n=11). In these sessions, subjects rinsed with water before and between samples.

Each subject was instructed to refrain from smoking, eating, chewing gum, and drinking anything, except water, for one hour prior to participation. At the start of each session, subjects rinsed their mouths with water 4 times for 30 seconds each and then expectorated for a total rinse time of 2 minutes. They were presented with two 10 ml samples. In the allulose condition the samples were water and allulose. While wearing nose clips, they put the whole sample in their mouth and after 1-2 seconds expectorated and then rinsed with water. Next, they repeated the tasting with the second sample. Their task was to select the sample that is different from water in a two-alternative forced-choice (2-AFC) trial. If unsure, they were instructed to guess. For the allulose + 20 mM NaCl session, the samples were water and allulose + 20 mM NaCl. Again, while wearing nose clips, they put the whole sample in their mouth and after 1-2 seconds expectorated and then rinsed with water. Next, they repeated the tasting with the second sample. Their task was to select the sample that is different from water in a 2-AFC trial. If unsure, they were instructed to guess. The same scenario was repeated using erythritol, erythritol with NaCl, sorbitol, and sorbitol with NaCl in place of allulose yielding two allulose conditions, two erythritol conditions, and two sorbitol conditions.

Detection thresholds were measured using a modified staircase method. Starting with the average threshold for each test sample (12.6 mM for allulose, 15.1 mM for erythritol, 15.1 mM for sorbitol) subjects made their selection of which sample they perceived as different from water. If their response was correct, they were presented with the same concentration until they gave four correct responses. If their response was incorrect, the next higher concentration was presented in ascending order until four correct responses were given in a row at the same concentration. After four correct responses, a descending order of concentrations was presented until an incorrect response was given. This pattern was followed until subjects completed five reversals in concentration direction (ascending to descending or descending to ascending). If the five reversals spread over more than three concentration-steps, however, testing continued until the five reversals remained within a three concentration-step range in order to clamp variability and avoid random walks on the staircase. The concentrations of the last four reversals were averaged to calculate each subject’s absolute detection threshold.

### Experiment 2 – Effect of Phlorizin

#### Hypothesis

We hypothesized that oral sensitivity to allulose, erythritol, and sorbitol when combined with NaCl and the SGLT inhibitor, phlorizin, will be reduced (higher detection threshold) compared to oral sensitivity to the same stimuli with sodium without phlorizin.

#### Subjects

The same subjects, who participated in the allulose and erythritol conditions for Experiment 1, participated in the allulose and erythritol conditions for Experiment 2. For the sorbitol condition, eleven healthy adults (7 female, 4 male; mean age = 42 years, S.D. = 9) participated.

#### Detection Threshold Method

Subjects completed six sessions each with a replicate. The sessions measured absolute detection thresholds for (i) allulose with 20 mM NaCl (ii) allulose with 20 mM NaCl and 0.2 mM phlorizin (iii) erythritol with 20 mM NaCl (iv) erythritol with 20 mM NaCl and 0.2 mM phlorizin (v) sorbitol with 20 mM NaCl (vi) sorbitol with 20 mM NaCl and 0.2 mM phlorizin. In these sessions, subjects rinsed with water before and between samples.

The detection threshold method was identical to the method used in Experiment 1 except that the comparative stimuli were sweetener + 20 mM NaCl and the sweetener + 20 mM NaCl and 0.2 mM phlorizin.

## RESULTS

All analyses were conducted using Statistica software (Version 13.5.0.17, Tibco), using an alpha value of <0.05 for allowing Type I errors.

### Allulose

The results for allulose can be seen in Figure 2. The addition of sodium had no impact on detection thresholds for allulose but oral treatment with 0.2 mM phlorizin increased thresholds (decreased sensitivity) to allulose by almost four-fold. A factorial repeated measures analysis of variance examining the detection thresholds for allulose revealed a significant main effect for condition, F(2, 66) = 132.76, p < .0001. Post-hoc Tukey HSD analyses showed the detection threshold for allulose with NaCl and phlorizin (Mean = 50.0 mM, S.D. = 14.2 mM) was significantly higher (p < .001) than the detection threshold of allulose alone (Mean = 12.6 mM, S.D. = 5.5 mM) and allulose with NaCl added (Mean = 11.9 mM, S.D. = 2.8 mM). Surprisingly, there was not a significant difference between the detection thresholds for allulose and allulose with the addition of NaCl. There was no effect of replication nor an interaction between condition and replication.

**Figure 2.**
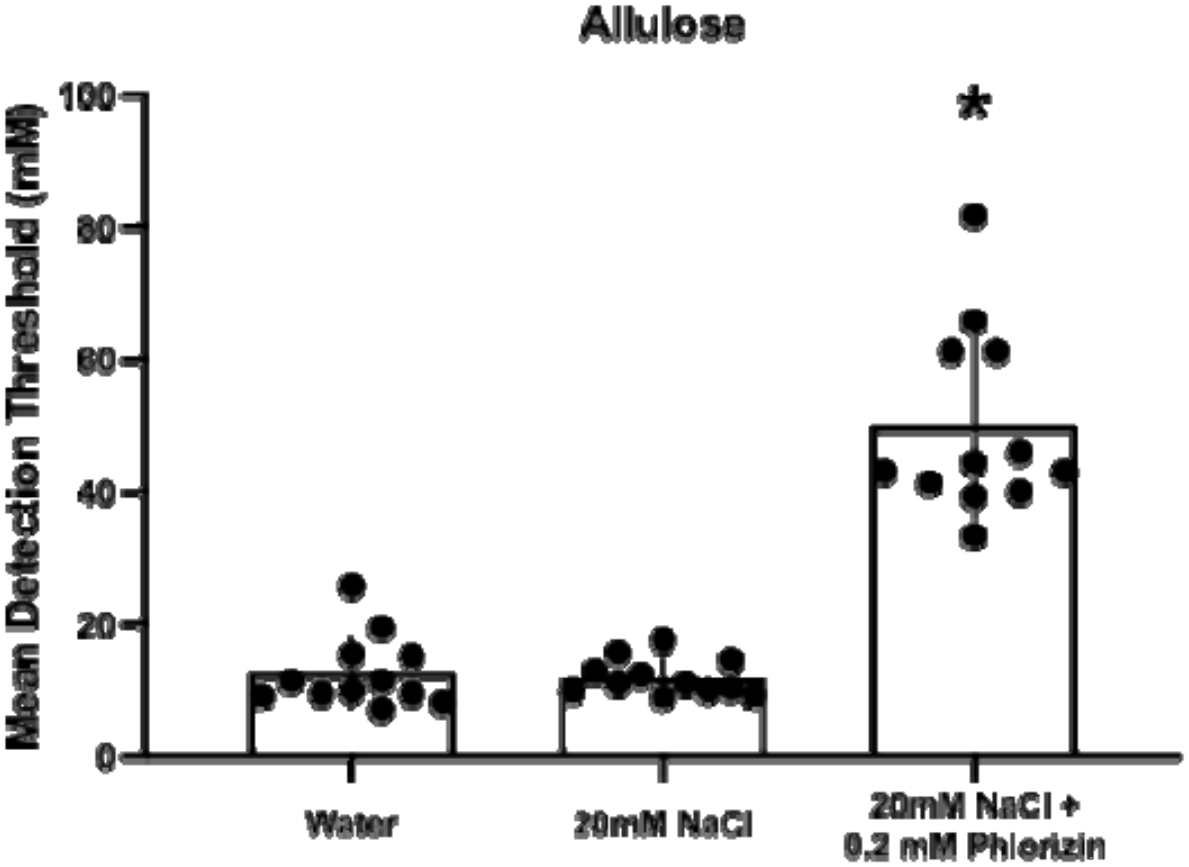
Impact of NaCl and Phlorizin on Allulose Detection Thresholds. There are three bars in Figure 2. From left to right the bars show: 1) Detection threshold with no treatment, 2) Detection threshold with 20 mM NaCl, 3) Detection threshold with 20 mM NaCl + 0.2 mM phlorizin. All treatments were paired with water rinses between stimuli. Twelve participants were tested in all conditions in duplicate (n=12). The error bars are standard errors of the mean. * indicates a significant difference p < 0.001.

Whether or not allulose is entering the cell via the SGLT pathway is not entirely clear, as the addition of NaCl did not increase sensitivity. On the other hand, treatment with phlorizin, which blocks the SGLT, did significantly increase the detection threshold for allulose.

### Erythritol

The results for erythritol can be seen in Figure 3. The addition of sodium had no impact on detection thresholds for erythritol but oral treatment with 0.2 mM phlorizin increased thresholds (decreased sensitivity) to erythritol by 3.5-fold. A factorial repeated measures analysis of variance examining the detection thresholds for erythritol revealed a significant main effect for condition, F(2, 60) = 82.62, p < .0001. Post-hoc Tukey HSD analyses showed the detection threshold for erythritol with NaCl and phlorizin (Mean = 53.6 mM, S.D. = 16.8 mM) was significantly higher (p < .001) than the detection threshold of erythritol alone (Mean = 15.1 mM, S.D. = 6.2 mM) and erythritol with NaCl added (Mean = 15.0 mM, S.D. = 7.9 mM). Similar to allulose, there was not a significant difference between the detection thresholds for erythritol and erythritol with NaCl. There was no effect of replication nor an interaction between condition and replication.

**Figure 3.**
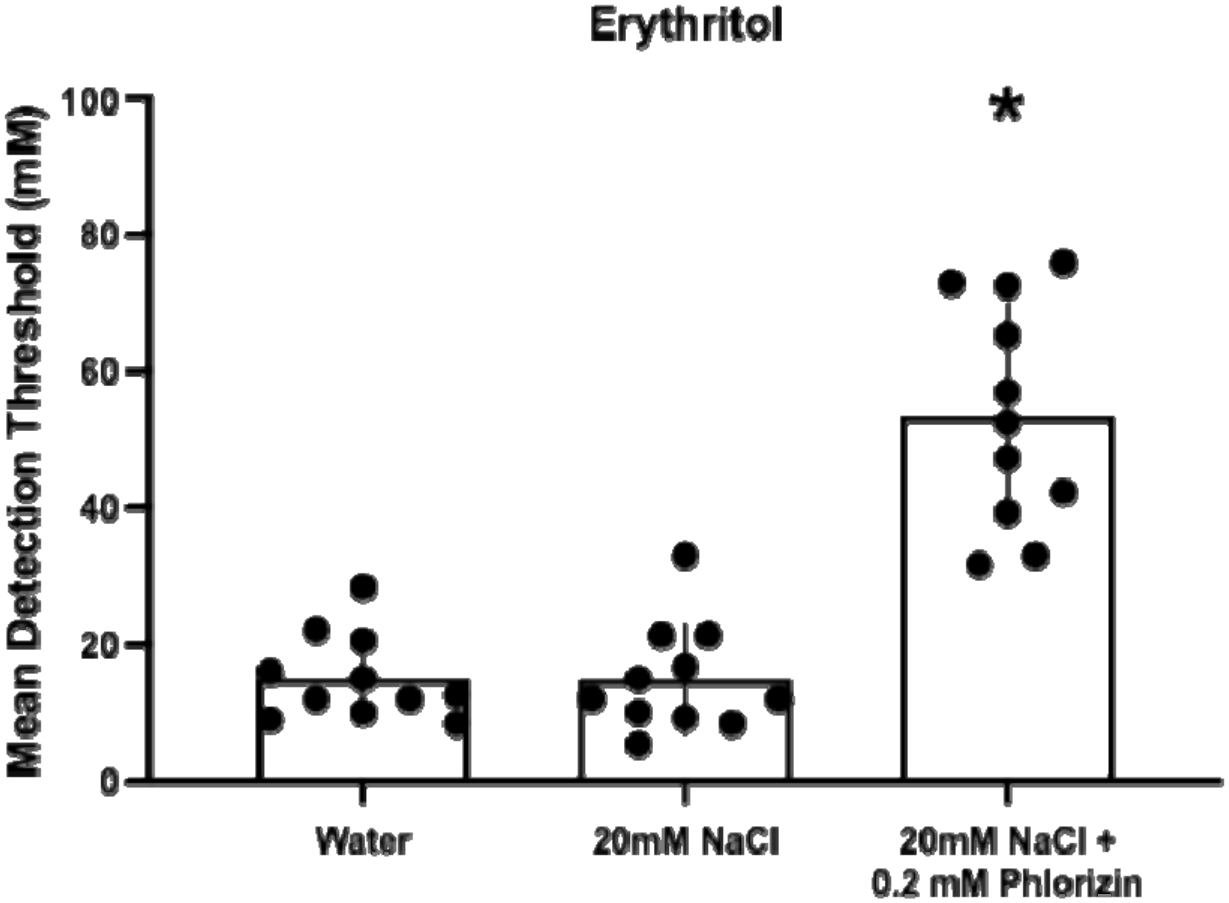
Impact of NaCl and Phlorizin on Erythritol Detection Thresholds. There are three bars in the Figure 3. From left to right the bars show: 1) Detection threshold with no treatment, 2) Detection threshold with 20 mM NaCl, 3) Detection threshold with 20 mM NaCl + 0.2 mM phlorizin. All treatments were paired with water rinses between stimuli. Eleven participants were tested in all conditions in duplicate (n=11). The error bars are standard errors of the mean. * indicates a significant difference p < 0.001.

Whether or not erythritol is entering the cell via the SGLT pathway is not entirely clear, as the addition of NaCl did not increase sensitivity. On the other hand, treatment with phlorizin, which blocks the SGLT, did significantly increase the detection threshold for erythritol.

### Sorbitol

The results for sorbitol can be seen in Figure 3. The addition of sodium had no impact on detection thresholds for sorbitol but oral treatment with 0.2 mM phlorizin increased thresholds (decreased sensitivity) to sorbitol by 3.5-fold. A factorial analysis of variance examining the detection thresholds for sorbitol revealed a significant main effect for condition, F(2, 60) = 97.82, p < .0001. Post-hoc Tukey HSD analyses showed the detection threshold for sorbitol with NaCl and phlorizin (Mean = 53.6 mM, S.D. = 14.6 mM) was significantly higher (p < .001) than the detection threshold of sorbitol alone (Mean = 15.1 mM, S.D. = 5.4 mM) and sorbitol with NaCl added (Mean = 15.0 mM, S.D. = 7.0 mM).

There was no effect of replication nor an interaction between condition and replication.

Whether or not sorbitol is entering the cell via the SGLT pathway is not entirely clear, as the addition of NaCl did not increase sensitivity. On the other hand, treatment with phlorizin, which blocks the SGLT, did significantly increase the detection threshold for sorbitol.

We wondered if there were sufficient test power to see the effect of NaCl on the detection threshold for sorbitol. Therefore, we tested an additional nine participants. Increasing the number of participants from 11 to 20 increased the test power of the experiment. With 11 participants there was no significant difference between the detection thresholds for sorbitol (Mean = 15.1 mM, S.D. = 5.4 mM) and sorbitol with NaCl added (Mean = 15.0 mM, S.D. = 7.0 mM), See Figure 4. Although still not significantly different from each other F(1, 76) = 2.85, p = 0.095, the means with 20 participants showed a trend toward greater sensitivity for detecting sorbitol with the addition of NaCl. The detection thresholds for sorbitol without NaCl was 13.9 mM, S.D. = 4.3 mM and sorbitol with NaCl added was 11.9, S.D. = 6.0. 11 of the 20 participants were reliably (consistently) more sensitive to sorbitol in the presence of NaCl, See Figure 5.

**Figure 4.**
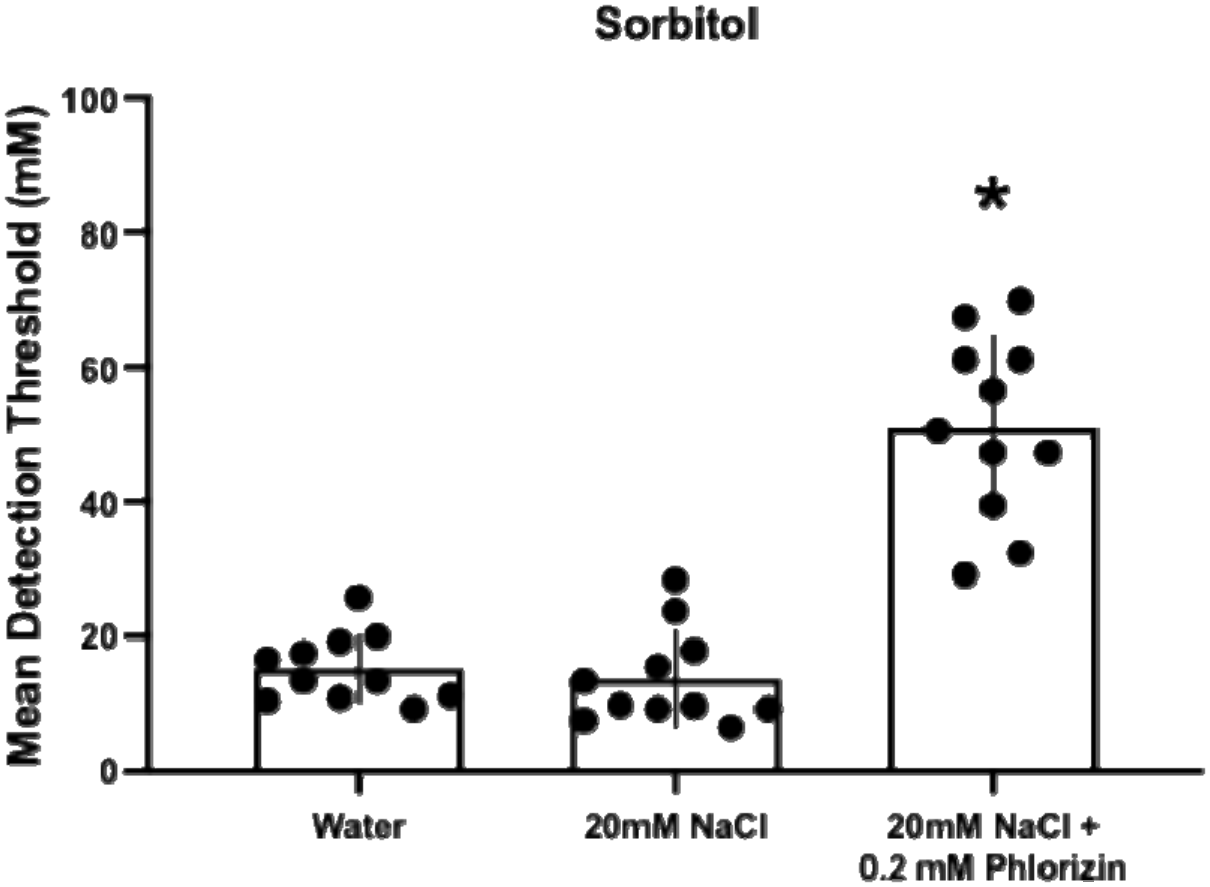
Impact of NaCl and Phlorizin on Sorbitol Detection Thresholds. There are three bars in Figure 4. From left to right the bars show: 1) Detection threshold with no treatment, 2) Detection threshold with 20 mM NaCl, 3) Detection threshold with 20 mM NaCl + 0.2 mM phlorizin. All treatments were paired with water rinses between stimuli. Eleven participants were tested in all conditions in duplicate (n=11). The error bars are standard errors of the mean. * indicates a significant difference p < 0.001.

**Figure 5.**
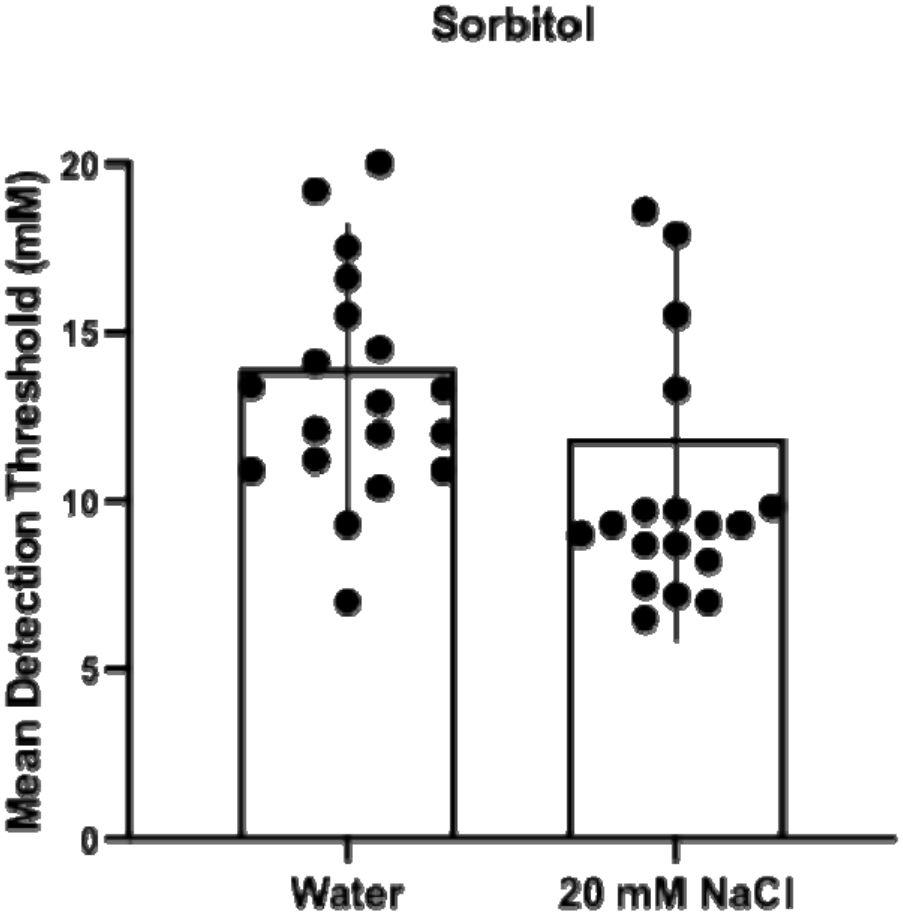
Impact of NaCl on Sorbitol Detection Thresholds with Additional Participants. There are two bars in the Figure 5. From left to right the bars show: 1) Detection threshold with no treatment, 2) Detection threshold with 20 mM NaCl. All treatments were paired with water rinses between stimuli. <u>Twenty</u> participants were tested in all conditions in duplicate. The error bars are standard errors of the mean (n=20). Eleven of twenty participants were consistently more sensitive to sorbitol (Thresholds reduced on both test trials) when sodium was added, p=0.095.

In the factorial analysis of variance, there was no effect of replication nor an interaction between condition and replication.

## DISCUSSION

The sodium-glucose cotransporter SGLT1 is an initial step in the oral glucose MSP and operates in parallel to the TAS1R2-TAS1R3 sweet taste pathway for oral glucose sensing in humans ^12^.

Although allulose, erythritol and sorbitol are sweet tasting and, therefore, engage the TAS1R2-TAS1R3 receptor ^17-19^, whether they engage SGLT1 or other transporters is unclear. Evidence that glucose engages oral SGLTs comes from experiments showing that glucose detection thresholds are lowered (sensitivity is enhanced) when 20 mM sodium (NaCl) is added ^12^. This effect is selective for glucose, as fructose and sucralose detection are not affected by the addition of 20 mM NaCl ^12^. Sodium may selectively enhance glucose sensitivity by facilitating glucose-sodium-linked transport via SGLT1 ^21^. In the first series of experiments here, we tested whether the addition of NaCl would lower the detection thresholds of allulose, erythritol and sorbitol. The addition of NaCl had no overall effect on the detection thresholds for any of these low-calorie polyol sweeteners. We noticed a slight trend of sodium to lower thresholds for sorbitol (more so than for erythritol and allulose), so we tested more participants (n=20) in duplicate. The trend was upheld with the addition of more participants, but was still not a significant effect, p=0.095. We also note that 11 of the 20 participants showed reduced sorbitol thresholds (increased sensitivity) consistently when sodium was added across both tests.

In a second series of experiments, we used phlorizin as an SGLT inhibitor ^20, 22^ to interfere with transport into cells and, thus, interfere with a MSP in the mouth. When phlorizin is added to glucose it significantly impaired oral threshold sensitivity, but did not affect oral sensitivity to fructose or sucralose^12^. The addition of phlorizin was predicted here to interfere with an MSP for allulose, erythritol, and sorbitol and raise their detection thresholds. As with glucose ^12^, we found the addition of 0.2 mM phlorizin significantly raised the detection thresholds (decreased sensitivity) for all three of these low-calorie sweeteners by more than three-fold, which suggests they are actively transported into cells and phlorizin interferes with this process.

It is curious that the addition of NaCl did not enhance sensitivity to these polyol sweeteners, yet phlorizin decreased sensitivity to them. These results place allulose, erythritol, and sorbitol as distinct in comparison with glucose (which showed significant effects with both NaCl (enhancement) and phlorizin (suppression)) or with fructose and sucralose (which showed no effects with either treatment) ^12^. Phlorizin is a natural phenolic glucoside chalcone common in apple trees. It is a non-selective inhibitor of SGLT1 and SGLT2 ^20, 22^. There are currently six known forms of SGLT transporters, although SGLT3 in humans is thought to be a glucose receptor and not a transporter ^23^. Previously we showed that phlorizin had no impact on fructose detection, supporting the involvement of SGLTs in oral glucose but not fructose signaling. Fructose may, however, be able to signal metabolically as it is transported by GLUT2, GLUT5, and GLUT8 ^15^. There is, however, some evidence that phlorizin may inhibit GLUTs in addition to SGLTs, such as GLUT2 and GLUT4 ^1^. From our results, we cannot conclude which MSP saccharide transporter components are involved in the oral sensing of allulose, erythritol, and sorbitol. Although their interactions with NaCl and phlorizin differ from those of glucose, we have shown that we can decrease human oral sensitivity to allulose, erythritol, and sorbitol by more than three-fold with the addition of phlorizin, suggesting an oral MSP that impacts taste sensitivity to these polyols is involved.

The glucose activation of an oral MSP combined with the TAS1R2-TAS1R3 sweet taste signaling creates a striking parallel between the glucose signaling abilities of the pancreatic beta islet cells of Langerhans and the signaling abilities of the oral cavity ^9, 24^. It has previously been reported that within the oral taste buds of mice reside: 1) sugar transporters, 2) kinases required to convert sugars into ATP via oxidative metabolism, and 3) an ATP sensor in the form of an ion channel, K_ATP_ ^2-3^. Recently we showed that humans also likely possess an SGLT glucose transporter as part of an MSP in the oral cavity ^12^. We compared glucose and the glucose analog MDG as a taste stimulus and found that like glucose, MDG was transported by SGLT as its detection threshold was lowered with the addition of NaCl and inhibited by phlorizin. However, MDG does not get oxidized to produce ATP, as it cannot be metabolized ^16^. This comparison allowed us to manipulate saccharide transport, the first step in the MSP, independently from the downstream metabolic signaling of ATP generation and the closure of K_ATP_ channels. The transport of sodium ions with glucose or MDG by SGLTs can electrogenically activate cells via sodium co-transport irrespective of whether ATP acts on K_ATP_ channels. Here we provide evidence that the three polyol sweeteners, allulose, erythritol, and sorbitol, also engage an oral MSP that likely involves transport into the cell, although the identify of the transporter(s) cannot be solely determined by the pharmacological inhibition with phlorizin.

### Explanations of Results

It is possible that SGLT1 transports allulose, erythritol, sorbitol, but does so in a way that is not sodium sensitive. SGLTs generate an independent electrogenic signal by co-transporting sodium into the cell with sugar (two sodium ions with each glucose or galactose molecule), which reduces cellular voltage and generates small currents. But since sodium appears minimally effective here, it is not likely part of the signal for these three polyols, with the possible exception of sorbitol, See Figure 5. It is also possible that allulose, erythritol, and sorbitol are transported into the cell via a non-SGLT means, such as via GLUTs that are phlorizin inhibited (GLUT2 and GLUT4). The signal that is reduced/inhibited by phlorizin would then either be due to the generation of ATP from metabolic oxidation of intracellular allulose, erythritol, sorbitol and reduction of subsequent ATP-sensitive K channels (K-ATP) activation (closure). But allulose and erythritol would not generate much ATP. Alternatively, there may be an intermediate intracellular signal involved with MSP signaling. Such intermediates are known to be highly important in pancreatic MSP signaling ^25^. Lastly, it is theoretically possible that there is a non-TAS1R taste receptor for allulose, erythritol, sorbitol that is inhibited by phlorizin.

Allulose, erythritol, and sorbitol are generating a signal that is inhibited by phlorizin, independently of their TAS1R2-TAS1R3 sweetener receptor activation, which we inhibited with lactisole (data not shown). This signal must either be from 1) cotransport with sodium (that is at maximum response and unaffected by additional sodium), or 2) transport via GLUT and subsequent generation of a small but sufficient level of ATP to close K_ATP_ channels, or 3) third unknown source of signal that is inhibited by phlorizin. [Phlorizin is only known to inhibit sugar transporters with the exception of SGLT3, which requires sodium to co-bind with sugar] ^26^. At this time, we cannot conclude which mechanism is transporting these three polyols into cells. Previously, ingestion of allulose and erythritol has been shown to stimulate release of satiety hormones from the gut including CCK, GLP-1, and PYY in the presence of the TAS1R2-TAS1R3 inhibitor lactisole, providing further support that there is another mechanism of rare sugar signaling in addition to the sweet taste receptor ^20^. We provide evidence here that they are signaling orally via a mechanism that is inhibited by phlorizin, likely a sugar transporter. This information has great value translationally for the design and engineering of reduced-calorie beverages and foods that yield strong reward signals, bolstering their likelihood of success at being ingested and improving health.

### Why does an oral metabolic signaling pathway matter?

In 1952 Hyman Kirsch created the first artificially sweetened beverage, No-Cal ginger ale made with calcium cyclamate to treat diabetics ^27-28^. Despite the almost century-long refinement of non-caloric or low-calorie sweeteners in beverages, diet sodas have only captured a very small share of the beverage market ^29^. Reasons for this have been attributed to: 1) non-sucrose-like sweetness, 2) non-sucrose-like bitterness and off-tastes, 3) non-sucrose-like lingering aftertaste ^30^, 4) consumer fear of artificial ingredients in foods ^31^, and 5) concerns about potential increased risk of medical pathologies, such as cancer ^32-33^. We hypothesize that the oral signaling pathways for sugars include oral metabolic signaling that noncaloric sweeteners cannot activate ^2-3^. This metabolic signal may be responsible for the historical lack of acceptance of diet sodas compared to sugared sodas. We speculate that it may be possible to reduce sugar levels in beverages and foods and have a preferred product, if the sugar signaling pathways that indicate the oral presence of metabolizable carbohydrates are activated together with the traditional sweet taste receptor, TAS1R2-TAS1R3. In other words, a key to oral “carbohydrate reward” signaling in reduced calorie foods and beverages may lie in the independent activation of an oral MSP.

## Acknowledgements

This work was sponsored by a grant from Suntory Global Innovation Center Limited to PASB. We thank Danielle Coyne and Lee O’Neill for administrative assistance with this project. Many thanks are given to Payton Harmon for assistance with graphs.

## Data Availability Statement

The data that support the findings of this study are available from the corresponding author upon reasonable request. Some data may not be made available because of privacy or ethical restrictions.

## Author Contributions

Conceptualization: PASB, AI, TO, YY, NER, RFM, LJF

Formal analysis: LJF, PASB

Funding acquisition: PASB

Investigation: AT

Methodology: PASB, AI, AT, TO, YY, NER, RFM, LJF

Project administration: PASB, LF

Resources: PASB, TO

Supervision: PASB, LJF

Validation: PASB, LJF, AT

Visualization: PASB, LJF, AT

Writing – original draft: PASB, LJF, AT

Writing – review & editing: PASB, NER, RFM, TO

